# HLApost: Robust HLA Genotyping from Limited RNA-seq Evidence

**DOI:** 10.64898/2026.12.24.776709

**Authors:** Jialu Liang, Musheng Yun, Xiandong Peng, Yilan Zhang, Hang Qiu, Matthew VanBrocklin, Dexiong Chen

## Abstract

**Motivation:** Allelic imbalance in human leukocyte antigen (HLA) class I expression can alter the repertoire of peptides presented by tumor cells. Single-cell RNA sequencing (scRNA-seq) enables the study of HLA expression across tumor and immune cell populations, but individual cells often yield too few informative reads for reliable HLA genotyping or allele-specific quantification.

**Results:** We introduce HLApost, a probabilistic method that infers HLA class I genotypes from single-cell or bulk RNA-seq data and estimates the fraction of transcripts attributable to each allele at a locus given its genotype. By grouping reads according to the alleles they support, HLApost retains information from reads compatible with multiple alleles. HLApost achieved the highest genotyping accuracy at every tested cell count in both 3^*′*^ and 5^*′*^ scRNA-seq benchmarks and reached 99.24% accuracy at G-group resolution in full-depth bulk RNA-seq. In mixtures with known genotypes, HLApost estimated the fraction of RNA attributable to each HLA allele with a mean absolute error of 4.39 percentage points using only 200 HLA read pairs. In a Merkel cell carcinoma relapse biopsy, HLApost recovered the reported allelic imbalance at HLA-B and HLA-C and found lower RNA abundance for both HLA-A alleles in tumor cells than in infiltrating immune cells. Together, these expression changes could narrow the repertoire of peptides presented by tumor cells.

**Availability and Implementation:** HLApost is available at https://github.com/the-sim-lab/Hlapost. Supporting data are available at https://doi.org/10.5281/zenodo.24122537.

**Supplementary Information:** Supplementary figures, tables, notes and algorithms accompany the manuscript.

## 1 Introduction

Human leukocyte antigen (HLA) class I molecules present intracellular peptides to CD8^+^ T cells (Fig. 1A). Variation at HLA-A, HLA-B and HLA-C shapes the repertoire of peptides presented to T cells. HLA class I genotype has been associated with response to immune checkpoint blockade (Chowell et al. 2018, 2019). Tumor cells can lose an HLA allele (McGranahan et al. 2017, Puttick et al. 2024) or express one allele much less than the other despite retaining both copies (Filip et al. 2023). Assessing allelic imbalance therefore requires both the patient’s genotype and the relative expression of each allele in tumor cells.

**Figure 1.**
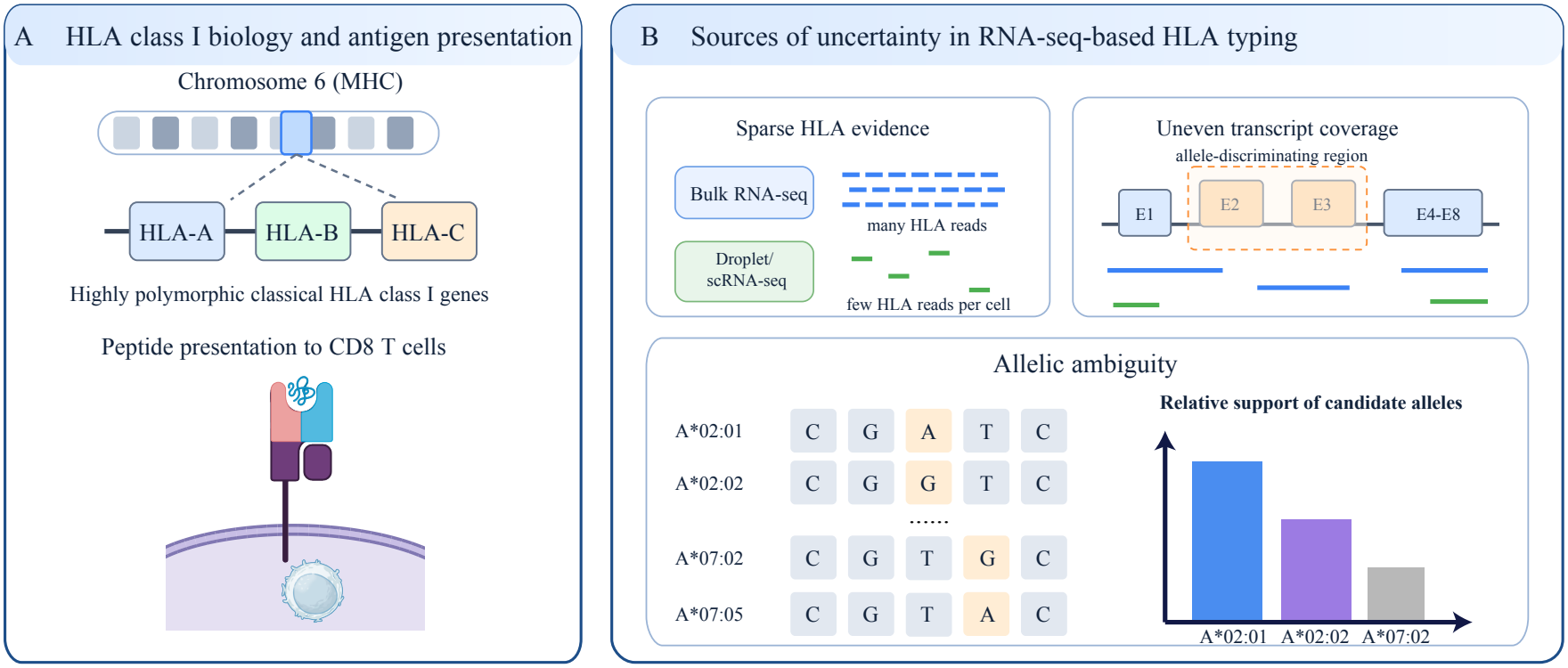
Antigen presentation and sparse evidence for HLA class I typing. (**A**) Classical class I loci and peptide presentation. (**B**) Sparse capture, uneven transcript coverage and reads shared by related alleles limit the evidence for genotyping.

Bulk RNA sequencing (RNA-seq) can obscure allelic imbalance in a biopsy. An allele that is weakly expressed in tumor cells may remain abundant in infiltrating immune cells. Single-cell RNA sequencing (scRNA-seq) allows researchers to examine HLA expression separately across cell types and states (Kang et al. 2023). In a Merkel cell carcinoma relapse biopsy, for example, comparing malignant and nonmalignant cells revealed allelic imbalance at HLA-B and HLA-C in the tumor population (Paulson et al. 2018, Darby et al. 2020).

Pooling cells from a donor increases the evidence for germline HLA typing. Estimating allelic expression in a rare cell population, however, relies on the few HLA reads from those cells. How well these reads distinguish alleles depends on which regions they cover (Fig. 1B). Many polymorphic sites in class I genes lie in exons 2 and 3, upstream of the regions preferentially sampled by 3^*′*^ protocols (Robinson et al. 2020, Solomon et al. 2023). Solomon et al. (2023) observed broader transcript coverage and roughly tenfold more HLA-mapped reads per million total reads in 5^*′*^ than in 3^*′*^ libraries. In our benchmark, the median fraction of mapped HLA class I reads overlapping exon 2 or 3 ranged from 2.97% to 32.23% across three 3^*′*^ cohorts and was 93.87% in the 5^*′*^ cohort (Supplementary Fig. S1). Consequently, even samples with similar numbers of HLA-mapped reads may differ substantially in the amount of information available for distinguishing alleles.

When matched genomic sequencing data are available, methods such as Kourami (Lee and Kingsford 2018), HLA-HD (Kawaguchi et al. 2017) and xHLA (Xie et al. 2017) can determine HLA genotypes independently of gene expression. RNA-seq offers an opportunity to recover HLA genotypes directly from existing transcriptomic data, as demonstrated by OptiType (Szolek et al. 2014), seq2HLA (Boegel et al. 2012) and arcasHLA (Orenbuch et al. 2020). The latter two also support expression quantification (Boegel et al. 2012, Filip et al. 2023). These capabilities have been extended to single-cell studies through approaches such as scHLAcount (Darby et al. 2020), which quantifies allelic expression given a genotype, and scIGD (Al Ajami et al. 2025), which integrates arcasHLA-based genotyping with allele-specific expression analysis. However, RNA-based genotyping depends on the expression of each allele. Under sparse coverage, a weakly expressed allele may escape detection, leading to an apparent homozygous genotype or an untyped locus (Szolek et al. 2014, Claeys et al. 2023, Solomon et al. 2023). Even when the genotype is known, sparse sampling can lead to unequal read counts between equally expressed alleles, making it difficult to distinguish genuine allelic imbalance from sampling noise.

To address these challenges, we developed HLApost, a probabilistic method for HLA class I genotyping and allele-specific expression analysis from bulk and single-cell RNA-seq data with limited allele-discriminating evidence. HLApost groups reads by their mismatch patterns across candidate alleles and scores each distinct pattern once, reducing computation while retaining information from reads compatible with multiple alleles. By incorporating population allele frequencies, HLApost estimates posterior probabilities for candidate genotypes. Given an inferred or independently determined genotype, it estimates allelic RNA fractions and their 95% credible intervals. HLApost achieved the highest genotyping accuracy at every tested cell count in both 3^*′*^ and 5^*′*^ scRNA-seq benchmarks and accurately estimated allelic RNA fractions from limited read counts in mixtures with known genotypes. Our reanalysis of the relapse biopsy reproduced the previously reported allelic imbalance at HLA-B and HLA-C. At HLA-A, despite relatively balanced allelic expression, both alleles showed markedly lower RNA abundance in tumor cells than in infiltrating immune cells.

## 2 Data and methods

### 2.1 Datasets and reference HLA genotypes

The 10x Genomics 3^*′*^ scRNA-seq benchmark considered in this work comprised 335 donors from three studies. GSE120221 included 19 bone-marrow donors profiled with v2 chemistry and 98-bp reads (Oetjen et al. 2018). GSE205796 and GSE324622 included lymphoblastoid cell lines from 48 and 268 donors, respectively. Both studies used v3.1 chemistry and 150-bp reads (Schott et al. 2022, Jones et al. 2026). The 10x Genomics 5^*′*^ benchmark included 19 peripheral T-cell samples from PRJNA744851, sequenced with 90-bp reads (Minervina et al. 2022). We evaluated donor-level predictions against reference genotypes obtained by laboratory typing or published exome-based calls (Gourraud et al. 2014, Abi-Rached et al. 2018).

The bulk RNA-seq benchmark comprised two lymphoblastoid cell line cohorts. We held out 267 GEUVADIS individuals for testing (ERP001942, 75/76-bp paired-end reads) and used reference genotypes obtained by sequence-specific oligonucleotide probe (SSOP) typing (Lappalainen et al. 2013). For external validation, we selected 196 individuals from the MAGE study (PRJNA851328, 150-bp paired-end reads) after excluding donors used for method development or included in previous test sets (Taylor et al. 2024). The MAGE reference genotypes were obtained from published laboratory HLA typing (Gourraud et al. 2014).

### 2.2 RNA-seq preprocessing and HLA read extraction

To make fair comparisons, we extracted HLA reads once per sample and supplied the same FASTQ files to all genotyping methods. We used BWA-MEM to align reads to a reference comprising 13,457 HLA-A, HLA-B and HLA-C coding sequences (Li 2013). For 10x scRNA-seq, we aligned the cDNA read (R2), assigning each retained read to a cell using the cell barcode and unique molecular identifier (UMI) extracted from R1. Within each library or reaction, we kept the first qualifying read for each distinct cell barcode–UMI combination. For GSE120221, we used Cell Ranger–corrected barcodes and UMIs. Where available, we used published cell and donor assignments, including Seurat metadata for GSE205796 and demuxlet assignments for GSE324622 (Kang et al. 2018). We included cells with at least one extracted HLA read and applied no additional doublet filtering. For bulk RNA-seq, we aligned paired-end reads to the same reference and retained both mates if either mate aligned.

### 2.3 Controlled subsampling of HLA reads and cells

For scRNA-seq, the full-input analysis pooled reads from all cells with at least one extracted HLA read for each donor. To assess genotyping as the number of available cells decreased, we randomly selected 200, 100, 50, 20 or 10 eligible cells per donor and pooled their reads. For bulk RNA-seq, the full-input analysis used all extracted HLA read pairs. We randomly sampled 20,000, 5,000, 2,000, 1,000, 500, 200 or 100 pairs per individual, keeping both mates together. At each reduced input size, we generated two subsamples per individual using independent random seeds.

### 2.4 Comparator methods and benchmarking

For HLA class I, G groups comprise alleles with identical nucleotide sequences across exons 2 and 3. P groups comprise alleles with identical amino acid sequences in the peptide-binding domains encoded by those exons (Robinson et al. 2020). We evaluated genotyping accuracy at G-group resolution. OptiType and arcasHLA were the primary comparators for HLA-A, HLA-B and HLA-C (Szolek et al. 2014, Orenbuch et al. 2020, Claeys et al. 2023). We ran OptiType v1.5.0 in RNA mode with GLPK and ran the arcasHLA genotyping workflow with its default read filters. For scRNA-seq, we used the single-end modes of both callers. We also evaluated T1K (Song et al. 2023), HISAT-genotype (Kim et al. 2019), HLApers (Aguiar et al. 2019), seq2HLA (Boegel et al. 2012), HLAforest (Kim and Pourmand 2013), HLA-VBSeq (Nariai et al. 2015), HLAminer (Warren et al. 2012), RNA2HLA (Chelysheva et al. 2021) and bwakit where compatible with the input. The archive also contains partial HLAProfiler results. No HLA-HD runs contributed to the accuracy comparison. Supplementary Table 1 reports G-group accuracy and the number of donors scored for each caller at four read depths.

### 2.5 Statistical analysis

At each locus, we paired the two predicted alleles with the two reference alleles to maximize the number of G-group matches. We counted both copies of homozygous genotypes, accepted documented alternative reference calls and scored missing calls as incorrect. We averaged scores across loci and then across sampling seeds within each individual. For paired comparisons, we resampled individuals 2,000 times and used the bootstrap percentiles to obtain a 95% confidence interval for the mean difference in accuracy (Supplementary Note 1).

In MAGE, we assessed calibration by comparing posterior genotype probabilities with the observed frequency of calls for which both predicted alleles matched the reference (Supplementary Tables 2 and 3). We also compared frequency-based and uniform genotype priors and assessed recovery of alleles outside the initial panel (Supplementary Table 4 and Supplementary Note 2).

We used GSE126321 and GSE111912 for method development (Osorio et al. 2019, Zhang et al. 2019). Some donors appeared in more than one dataset. Supplementary Table 5 documents identifiable donor overlap among the development, bulk and single-cell datasets. To assess its effect, we repeated the single-cell comparisons after excluding overlapping donors and also evaluated the subset of donors eligible at every tested cell count (Supplementary Table 6). Supplementary Note 3 details these analyses and the barcode and read filters.

### 2.6 Computational benchmarking

We benchmarked the callers on compute nodes equipped with AMD EPYC 7702 processors, using extracted HLA reads as input. HLApost used one thread per run, and OptiType and arcasHLA each used two. For each run, we measured wall-clock time (seconds) and peak resident set size (MiB). We summarized run completion by cohort and compared runtimes across callers for runs matched by donor and input size (Supplementary Tables 7–9 and Supplementary Note 4).

### 2.7 Simulation and validation of allelic RNA fractions

We mixed reads from 30 pairs of GEUVADIS homozygotes with distinct G groups (54 individuals, 14 HLA-A pairs, four HLA-B pairs and 12 HLA-C pairs) selected for concordant frozen full-depth calls. For the two samples, allocated read counts *n*_*X*_, *n*_*Y*_ and full-depth target-locus assignment rates *r*_*X*_, *r*_*Y*_ gave the expected fraction *n*_*X*_*r*_*X*_*/*(*n*_*X*_*r*_*X*_ + *n*_*Y*_ *r*_*Y*_). We used six target fractions (0.02, 0.05, 0.10, 0.20, 0.35 and 0.50), four input sizes (200, 1,000, 5,000 and 20,000 extracted HLA read pairs) and two draws per combination, yielding 1,440 mixtures. Integer rounding affects the design-expected target, and sampling changes the realized locus composition. The source genotype was supplied for quantification. We compared HLApost with arcasHLA quantification (Filip et al. 2023) and an informative-read counting baseline. A normal-approximation binomial MAE reference, 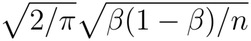, used a heuristic informative-fragment count *n* floored at one and was calculated per mixture before averaging. Bootstrap intervals used 2,000 draws of source allele pairs with their mixtures and seeds retained together.

Interval coverage used the design-expected allele fraction. For this study, we called an allele depleted when the upper bound of its 95% credible interval was below 20% of the RNA from that locus. Mixtures at 0.35 and 0.50 served as controls. At the most imbalanced target, we also evaluated de novo typing and used source labels to calculate the realized fraction among read pairs assigned to the target locus. Supplementary Tables 10 and 11 give the mixture results. Supplementary Note 5 describes source selection, interval coverage and sensitivity to the quantification grid.

We compared folded RNA fractions with the fraction of DNA copies attributable to the minor allele (minor-allele copy number divided by total copy number) from DepMap 24Q4 across 93 CCLE lines (PRJNA523380) (Ghandi et al. 2019, Broad DepMap 2024). Association intervals resampled cell lines with their loci together.

### 2.8 Merkel cell carcinoma case study

For the Merkel cell carcinoma case (GSE118056, patient 9245-3) (Paulson et al. 2018), we inferred the genotype from peripheral blood RNA-seq. We fixed this genotype for separate tumor, tumor-infiltrating immune and blood immune estimates, and for five tumor-cell subsamples at each of six sizes (50–2,000 cells). We used arcasHLA quant and allele-supporting counts at discriminating sites as computational cross-checks (Supplementary Note 6).

## 3 Algorithm

### 3.1 Overview of HLApost

HLApost types HLA-A, HLA-B and HLA-C from single-cell reads pooled within a donor or from bulk RNA-seq (Fig. 2A). Exact 12-mer seeds guide competitive ungapped matching against target alleles and decoy loci. Fragments with the same mismatch pattern across alleles form an evidence class. HLApost scores that pattern once and retains the number of supporting fragments (Fig. 2B). A diploid model combines these counts with population allele frequencies, allowing the two alleles of a heterozygote to contribute unequal shares of the RNA (Fig. 2C). HLApost reports the most probable genotype and its model-based probability within the candidate set. Given a fixed heterozygous genotype, it estimates the allelic RNA fraction and a credible interval (Fig. 2D). Supplementary Algorithms S1 and S2 describe the two calculations.

**Figure 2.**
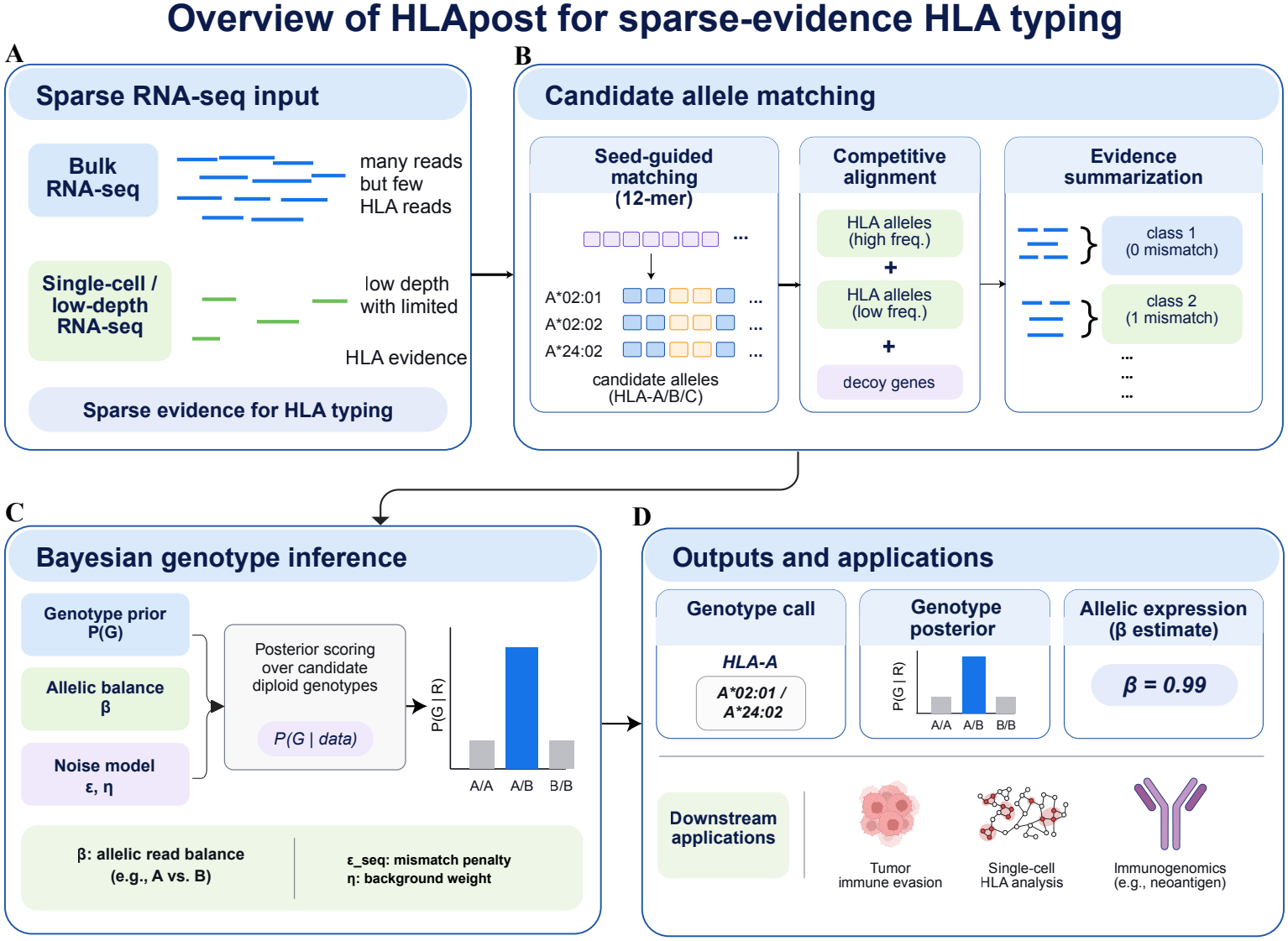
HLApost workflow. (**A**) Limited RNA-seq evidence. (**B**) Seed-guided matching and evidence classes. (**C**) Diploid Bayesian scoring. (**D**) Genotype posterior and the allelic RNA fraction *β* for a fixed genotype. The illustrated *β* = 0.99 is a fraction estimate conditional on the genotype.

### 3.2 HLApost reference panel and candidate allele set

Candidate coding sequences were from IPD-IMGT/HLA 3.46.0, excluding null alleles (Robinson et al. 2020). Bulk representatives were selected from coding sequences at least 90% of the locus modal length. To choose one representative per two-field allele, we selected the most frequent coding-sequence length, using the longer length if tied. Among records of that length, we chose the lowest-numbered record. Pooled single-cell runs enabled partial-allele imputation. Fourteen non-target class I loci (HLA-E, -F, -G, -H, -J, -K, -L, -N, -S, -T, -U, -V, -W and -Y) contributed one decoy each for competitive assignment.

The common panel included alleles at frequency ≥ 10^−4^ in any population in the archived arcasHLA `hla_freq.tsv` (Orenbuch et al. 2020). We used the unweighted mean of its five population columns for all samples, including MAGE. In bulk runs, one pass added up to ten rare full-length candidates per locus based on positive net mismatch gain when replacing an allele of the initial maximum a posteriori (MAP) genotype, requiring improved matches for at least two distinct pairs. We recomputed evidence and background scores with locus assignments fixed. Added candidates used their mean frequency floored at 10^−6^, including unlisted alleles. At each pass, candidate weights were floored at the smallest positive locus weight (10^−6^ if all were zero), then normalized. Under Hardy–Weinberg proportions, the prior is 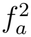 for a homozygote and 2*f*_*a*_*f*_*b*_ for an unordered heterozygote.

### 3.3 Probabilistic HLA genotype inference

Exact 12-mer seeds on both strands identify ungapped offsets. For bulk reads an offset must overlap at least min(read length, 30) reference bases. Mismatch scoring ignores padded and ambiguous bases. Each mate is scored independently, without an insert-length constraint. For paired reads we sum the best mate mismatch counts, using one mate if only one has a finite match. We discard fragments with no compatible match. A candidate above the ⌈0.06ℓ⌉ mismatch cap is incompatible, where ℓ is the total sequenced length of the scored mates or the single-end read. A fragment is used only when its best compatible target locus scores strictly better than every competing target or decoy locus. We group fragments with identical candidate-wise mismatch counts and incompatibility flags into classes *e*_*c*_ of multiplicity *n*_*c*_.

For fragment *i* and locus *l*, the assignment score is 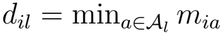, where *m*_*ia*_ is the fragment mismatch count for candidate *a*. Excluding tied best loci reduces the use of ambiguous paralog reads. Grouping fragments into evidence classes preserves their combined score under the model because the class members share all candidate scores.

For allele *a*, let 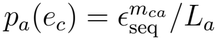 be its class score for *m*_*ca*_ mismatches and representative coding length *L*_*a*_, where *ϵ*_seq_ = 0.01. Incompatible alleles have score zero. We enumerate unordered genotypes *G* = (*a, b*) once, with allele indices *a* ≤ *b*. For a genotype and an RNA fraction *β* from allele *a*, the log pseudo-likelihood is

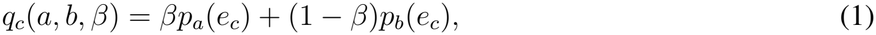

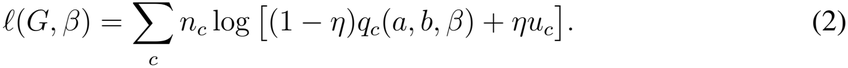

The background weight is *η* = 0.02. The class background *u*_*c*_ is 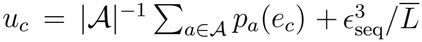, where 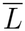 is the mean coding length of the current panel. It is fixed across genotypes in a pass. For a homozygote *q*_*c*_ = *p*_*a*_(*e*_*c*_). Here *β* describes the relative contribution to observed fragments under the coding-length adjustment. The mismatch score does not model the positional coverage bias of 3^*′*^ or 5^*′*^ libraries.

For heterozygote typing we use a discrete Beta(3,3)-shaped prior with weights *w*_*j*_ ∝ [*β*_*j*_ (1 − *β* _*j*_)]^2^ normalized on *β*_*j*_ ∈ {0.20, 0.25, … , 0.80} . With *M* (*G*) = ∑_*j*_ *w*_*j*_ exp[ℓ(*G, β*_*j*_)] (or the unmixed likelihood for a homozygote), the genotype posterior is

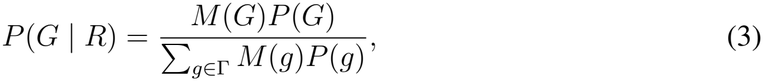

where Γ is the unordered candidate genotype set. We evaluate the sum in log space. Bulk typing reports the MAP allele pair. Pooled single-cell typing sums posteriors over all allele pairs mapping to the same unordered G-group pair, retaining both copies of a homozygote, and reports the most probable group pair.

### 3.4 Posterior estimation of the allelic RNA fraction

Given a fixed heterozygous genotype, quantification reuses the evidence and log-likelihood with a uniform prior over 400 equally spaced values *β*_*j*_ from 0.0025 to 0.9975. For each grid point,

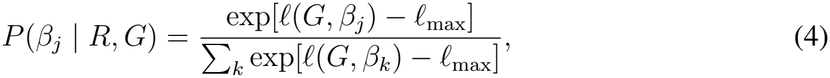

where ℓ_max_ is the highest log-likelihood on the quantification grid. The point estimate is the posterior median, and the 2.5th and 97.5th percentiles define the equal-tailed 95% credible interval.

We report *P* (*β <* 0.20 | *R, G*) + *P* (*β >* 0.80 | *R, G*) and call an allele depleted if the upper endpoint of its own 95% credible interval is below 0.20. The heuristic informative-fragment count sums class multiplicities where the two alleles differ in mismatch distance, treating incompatibility as a worse match than any compatible one. The interval conditions on the supplied genotype and on the retained fragments. The typing grid restricts the range of allelic imbalance that a heterozygous candidate can explain. Fixing the genotype allows the quantification grid to extend toward zero and one, where one allele contributes little RNA.

## 4 Experiments

HLApost accepts single-cell cDNA reads pooled by donor or paired-end reads from bulk RNA-seq. The typing workflow reports a genotype and its posterior probability at each locus. When a genotype is supplied, the quantification workflow estimates an RNA fraction for each allele and reports a 95% credible interval. We evaluated these outputs separately against reference genotypes and known RNA mixtures before applying both workflows to the relapse biopsy.

### 4.1 Performance on 10x 3^*′*^ single-cell RNA-seq

Across three 10x 3^*′*^ studies, HLApost achieved 97.56% accuracy using all eligible cells from 335 donors and 77.36% with 10 cells per donor (Table 1). HLApost reached the highest accuracy at every tested cell count. At 10 cells, its paired gain over OptiType was 16.59 percentage points (95% CI 14.95–18.16). HLApost called 99.45% of loci at 10 cells, with 77.79% allele accuracy among calls (Supplementary Fig. S2). Figure 3A shows the 3^*′*^ cohorts grouped by read length. At 10 cells, accuracy reached 80.14% in the two 150-bp 3^*′*^ cohorts and 31.14% in the 98-bp cohort. These cohorts also differed in cell source and library chemistry. The 10-cell paired differences favored HLApost in all three cohorts (Fig. 3B).

**Figure 3.**
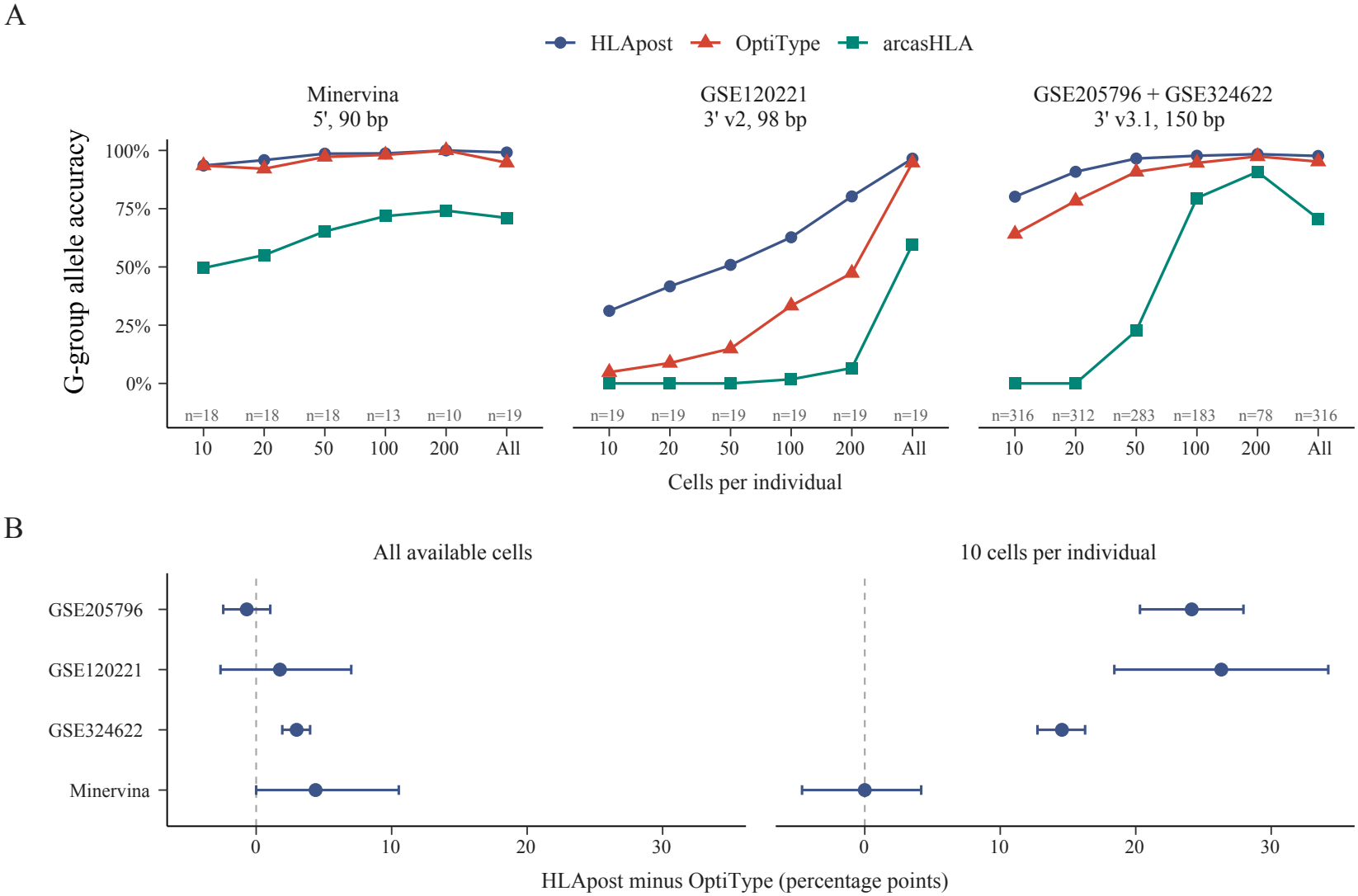
Typing in 10x single-cell RNA-seq. (**A**) G-group allele accuracy by number of cells, with eligible counts below each curve. Full uses all cells with an extracted HLA read. (**B**) Paired HLApost–OptiType differences at full input and at 10 cells, with 95% bootstrap intervals.

**Table 1.**
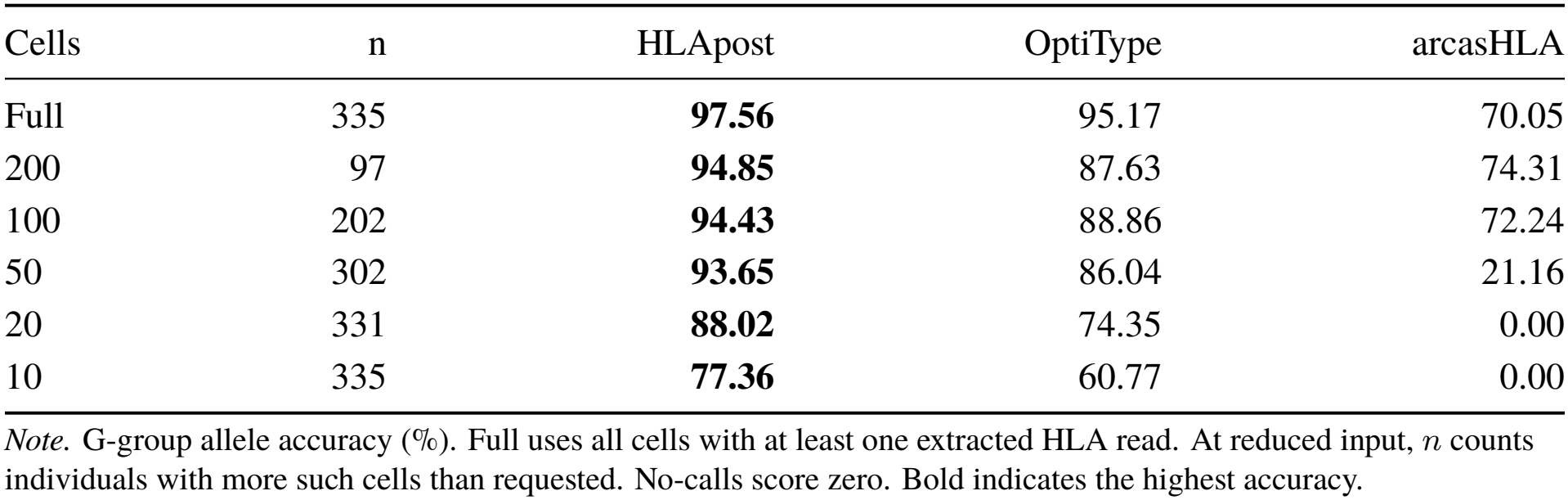
HLA class I typing accuracy in the three 10x 3^*′*^ datasets.

| Cells | n | HLApost | OptiType | arcasHLA |
|---|---|---|---|---|
| Full | 335 | **97.56** | 95.17 | 70.05 |
| 200 | 97 | **94.85** | 87.63 | 74.31 |
| 100 | 202 | **94.43** | 88.86 | 72.24 |
| 50 | 302 | **93.65** | 86.04 | 21.16 |
| 20 | 331 | **88.02** | 74.35 | 0.00 |
| 10 | 335 | **77.36** | 60.77 | 0.00 |

*Note.* G-group allele accuracy (%). Full uses all cells with at least one extracted HLA read. At reduced input, *n* counts individuals with more such cells than requested. No-calls score zero. Bold indicates the highest accuracy.

Fewer donors contributed enough HLA-positive cells for the larger subsamples. Several single-cell donors also appeared in the bulk or development sets (Supplementary Table 5). Among the 97 donors eligible at every count, 10-cell accuracy was 71.05% for HLApost and 50.00% for OptiType. After excluding donors with known overlap, HLApost retained an accuracy advantage of 15.96 percentage points among the remaining 248 donors (Supplementary Table 6, Supplementary Note 3).

### 4.2 Performance on 10x 5^*′*^ single-cell RNA-seq

We evaluated the 10x 5^*′*^ protocol in 19 peripheral T-cell samples. With all eligible cells, HLApost achieved 99.12% accuracy. With 10 cells per donor, accuracy reached 93.52% across the 18 eligible samples (Fig. 3A). HLApost reached the highest accuracy at every tested cell count (Table 2). Among the 10 donors eligible at every cell count, 10-cell accuracy was 99.17% (Table 3). Supplementary Fig. S3 shows accuracy as each method retains progressively fewer calls. At 10 cells, the frequency prior improved exact G-group genotype accuracy over the uniform prior by 19.75 percentage points in 3^*′*^ data and 23.15 points in 5^*′*^ data (Supplementary Table 4B).

**Table 2.**
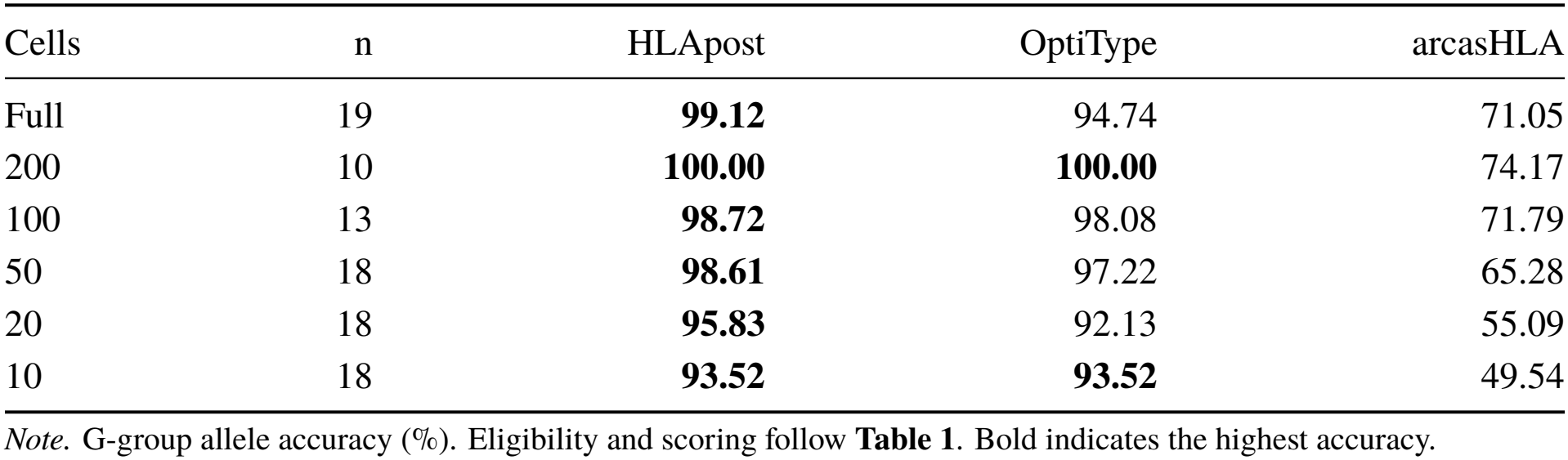
HLA class I typing accuracy in 10x 5^*′*^ RNA-seq.

| Cells | n | HLApost | OptiType | arcasHLA |
|---|---|---|---|---|
| Full | 19 | **99.12** | 94.74 | 71.05 |
| 200 | 10 | **100.00** | **100.00** | 74.17 |
| 100 | 13 | **98.72** | 98.08 | 71.79 |
| 50 | 18 | **98.61** | 97.22 | 65.28 |
| 20 | 18 | **95.83** | 92.13 | 55.09 |
| 10 | 18 | **93.52** | **93.52** | 49.54 |

*Note.* G-group allele accuracy (%). Eligibility and scoring follow **Table 1**. Bold indicates the highest accuracy.

**Table 3.** Single-cell typing accuracy with a fixed donor set or after excluding donors shared across datasets.

| Set | Cells | *n* | HLApost | OptiType | arcasHLA |
|---|---|---|---|---|---|
| 3′, fixed | All | 97 | **98.11** | 97.59 | 85.40 |
| 3′, fixed | 10 | 97 | **71.05** | 50.00 | 0.00 |
| 5′, fixed | All | 10 | 98.33 | **100.00** | 75.00 |
| 5′, fixed | 10 | 10 | **99.17** | 96.67 | 53.33 |
| 3′, excl. | All | 248 | **97.11** | 94.42 | 67.74 |
| 3′, excl. | 10 | 248 | **75.64** | 59.68 | 0.00 |

*Note.* Fixed sets contain the same donors at every cell count, each with more than 200 HLA-positive cells. Excl. removes identifiable 3′ donors shared with the bulk or development cohorts. All denotes all eligible cells. Bold marks the highest G-group allele accuracy (%) in each row. Intermediate cell counts and paired differences are in Supplementary Table 6.

### 4.3 Performance on bulk RNA-seq

We evaluated HLApost, OptiType and arcasHLA on 267 GEUVADIS and 196 MAGE samples. With all extracted HLA reads, HLApost achieved 99.24% accuracy across the 463 individuals (Table 4). Accuracy remained 96.60% with 200 HLA read pairs and 92.17% with 100 pairs. At 100 pairs, the paired gain over OptiType was 20.66 percentage points (95% CI 19.33–22.14). arcasHLA returned two locus calls at 200 pairs and none at 100 pairs. Call rates and allele accuracy among called loci at each read depth are shown in Supplementary Fig. S4. Supplementary Table 1 and Supplementary Note 1 give the results for additional callers and the scoring rules.

**Table 4.** HLA class I typing accuracy in bulk RNA-seq.

| Read pairs | n | HLApost | OptiType | arcasHLA |
|---|---|---|---|---|
| Full | 463 | 99.24 | **99.28** | 98.52 |
| 20,000 | 463 | 99.21 | **99.23** | 98.42 |
| 5,000 | 463 | **99.24** | 98.97 | 97.61 |
| 2,000 | 463 | **99.17** | 98.29 | 96.62 |
| 1,000 | 463 | **99.10** | 97.26 | 94.62 |
| 500 | 463 | **98.63** | 94.42 | 65.41 |
| 200 | 463 | **96.60** | 86.18 | 0.07 |
| 100 | 463 | **92.17** | 71.51 | 0.00 |

*Note.* G-group allele accuracy (%). No-calls score zero. *n* counts individuals, with one run at full input and two runs per downsampled read count. Full uses all extracted HLA read pairs. Bold indicates the highest accuracy.

In MAGE, 98.28% of calls with a posterior probability of at least 0.99 matched both reference alleles at G-group resolution. Calibration and prior sensitivity are reported in Supplementary Tables 2–4 and Supplementary Note 2. At full depth, the initial common-allele panel contained a G-group representative for all but six reference allele copies across GEUVADIS and MAGE. Three of those six were represented in the rare-allele search panel. HLApost retrieved and correctly called all three. At 100 read pairs, the 13-donor MAGE prior sensitivity analysis recovered both alleles at 36 of 39 loci under the population-frequency prior and at 33 loci when every genotype received equal weight (Supplementary Note 2). These comparisons distinguish the contribution of the reference panel from that of the prior when read support is sparse.

### 4.4 Computational efficiency

HLApost achieved the shortest runtime and lowest peak memory usage across all three data types (Table 5). Using all eligible cells per donor, HLApost processed 10x 3^*′*^ and 5^*′*^ scRNA-seq samples in 4.64 and 7.81 s, respectively, with peak memory usage of 110 and 134 MiB. For full-depth bulk RNA-seq, HLApost required 283 s and 2,120 MiB per sample, compared with 1,102 s and 24,109 MiB for OptiType. HLApost maintained its computational advantage after subsampling. Among full-depth bulk samples successfully processed by all three callers, OptiType took a median of 3.95 times as long as HLApost. Run completion and matched runtime comparisons are reported in Supplementary Tables 7–9 and Supplementary Note 4.

**Table 5.** Wall-clock time and peak memory by data type and input size.

|  |  | Time (s) |  | Peak RSS (MiB) |  |
| Data | Method | Full | Sparse | Full | Sparse |
|---|---|---|---|---|---|
| 10x 3′ | HLApost | **4.64** | **3.20** | **110.17** | **106.11** |
|  | OptiType | 10.41 | 9.37 | 312.59 | 230.11 |
|  | arcasHLA | 9.57 | 8.45 | 775.71 | 752.49 |
| 10x 5′ | HLApost | **7.81** | **3.35** | **133.69** | **107.58** |
|  | OptiType | 86.22 | 12.43 | 4953.48 | 445.15 |
|  | arcasHLA | 17.94 | 8.11 | 865.17 | 768.91 |
| Bulk | HLApost | **283.16** | **1.35** | **2120.36** | **89.79** |
|  | OptiType | 1101.53 | 12.55 | 24109.25 | 247.35 |
|  | arcasHLA | 462.62 | 7.40 | 4434.14 | 753.34 |

*Note.* RSS denotes resident set size. Values are means of cohort medians weighted by the number of successful runs. Full input uses all HLA-positive cells per donor or all extracted HLA read pairs. Sparse input uses 10 cells per donor or 100 HLA read pairs. Bold indicates the lowest value in each column within each data type. Run counts are given in Supplementary Tables 7–8.

### 4.5 Allelic-fraction accuracy and depletion detection

We evaluated 1,440 controlled mixtures with target fractions from 0.02 to 0.50. With the source genotype supplied, the mean absolute error (MAE) of HLApost’s RNA-fraction estimates fell from 4.39 to 0.87 percentage points as input increased from 200 to 20,000 HLA read pairs (Fig. 4A, Table 6, Supplementary Table 10). The nominal 95% intervals covered 96.4% of expected fractions at 200 pairs and 70.6% at 20,000 pairs. The two methods had similar mean absolute errors. Relative to arcasHLA-quant, HLApost differed by +0.07 percentage points at 200 pairs and −0.21 percentage points at 20,000 pairs. Supplementary Table 11 and Supplementary Note 5 give the coverage and de novo typing results for the most imbalanced mixtures.

**Figure 4.**
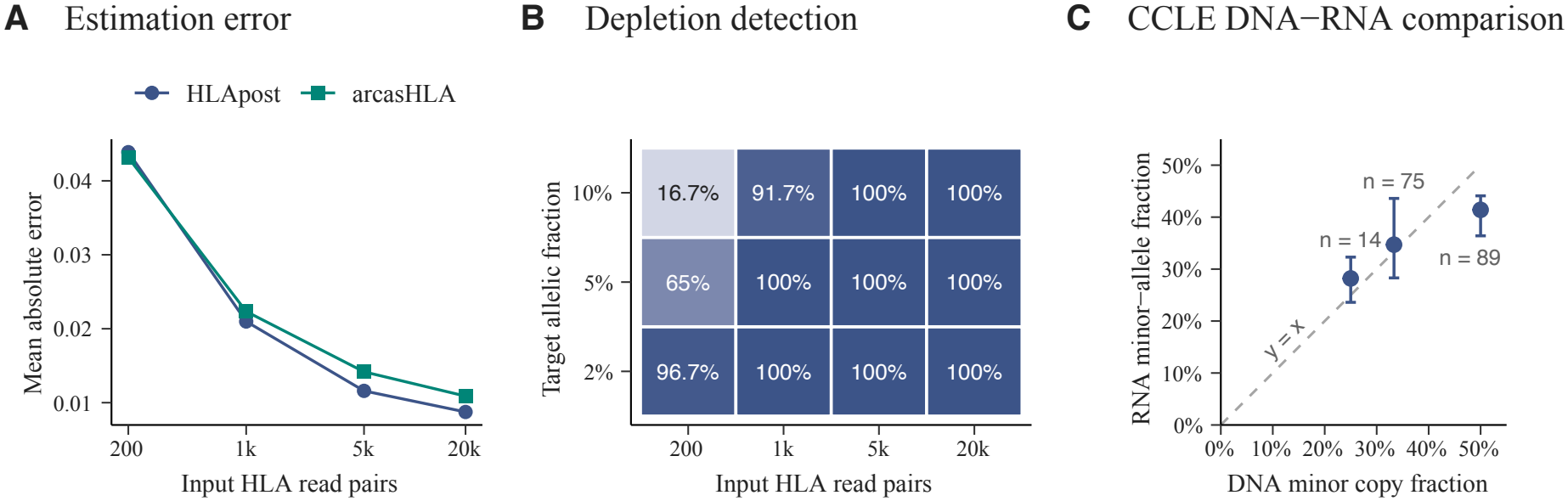
Allelic RNA fractions. (**A**) Mean absolute error and (**B**) depletion detection in known-genotype mixtures. Each detection cell summarizes 60 mixtures. (**C**) Folded CCLE RNA fractions by minor-allele DNA fraction. Points show medians, bars show interquartile ranges and the dashed line shows equality.

**Table 6.**
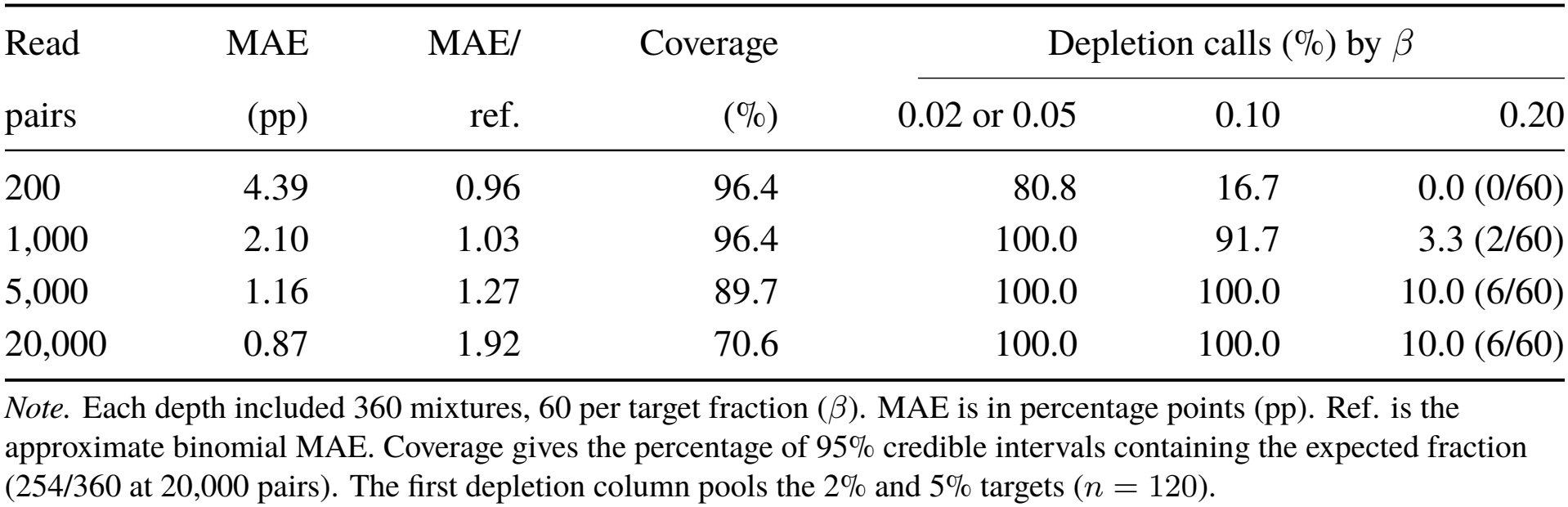
Allelic-fraction accuracy, interval coverage, and depletion calls by HLA read depth with known genotypes.

We called an allele depleted when its entire 95% credible interval fell below the study threshold of 20% of locus RNA. HLApost detected depletion in 58 of 60 mixtures with a 2% target RNA fraction at 200 HLA read pairs. At 5,000 pairs, HLApost detected depletion in every mixture with a target fraction of 2%, 5% or 10% (Fig. 4B, Supplementary Table 10).

Across 93 CCLE lines, HLApost inferred a homozygous genotype from RNA at 93 of 99 loci with an estimated minor-allele DNA copy number of zero. We then asked whether imbalance in RNA tracked differences in DNA dosage. Among the 178 loci with a heterozygous RNA call and a positive minor-allele DNA copy number, folded RNA fractions showed a positive association with the minor-allele DNA fraction (Spearman *ρ* = 0.336, 95% bootstrap CI 0.171–0.487, Fig. 4C).

The mixture design also allowed us to ask how much of the interval undercoverage arose during read sampling. At 20,000 pairs and a target fraction of 0.02, the 95% interval covered the design fraction in 19 of 60 mixtures and the realized fraction in 26 of 60. Increasing the quantification grid from 400 to 1,600 points changed none of the depletion decisions in an 18-condition sensitivity analysis (**Supplementary Note 5**).

### 4.6 Case study: allele-specific HLA expression in relapsed Merkel cell carcinoma

In patient 9245-3, Paulson et al. (2018) reported lower HLA-A expression in a Merkel cell carcinoma biopsy at relapse after combination immunotherapy. Darby et al. (2020) reanalyzed the same data with scHLAcount and identified allelic imbalance at HLA-B and HLA-C. HLApost inferred the class I genotype from peripheral-blood RNA-seq. Using this genotype, we separately analyzed 5,736 blood immune cells, 121 tumor-infiltrating immune cells and 3,971 tumor cells (Fig. 5A). For *HLA-C*04:01*, the HLApost estimate was close to the published scHLAcount estimate of 6.3% (Darby et al. 2020). Both methods identified depletion of *HLA-B*35:01*, although scHLAcount estimated a higher fraction (13.4%). Supplementary Note 6 details the computational comparisons. The inferred allele pairs and clinical details are given in Supplementary Note 6. HLApost reproduced the reported HLA-B and HLA-C imbalance in tumor cells. In the tumor, *HLA-B*35:01* accounted for 3.7% of HLA-B RNA and *HLA-C*04:01* for 6.2% of HLA-C RNA. Each contributed over 40% at its locus in both immune-cell groups (Fig. 5A).

**Figure 5.**
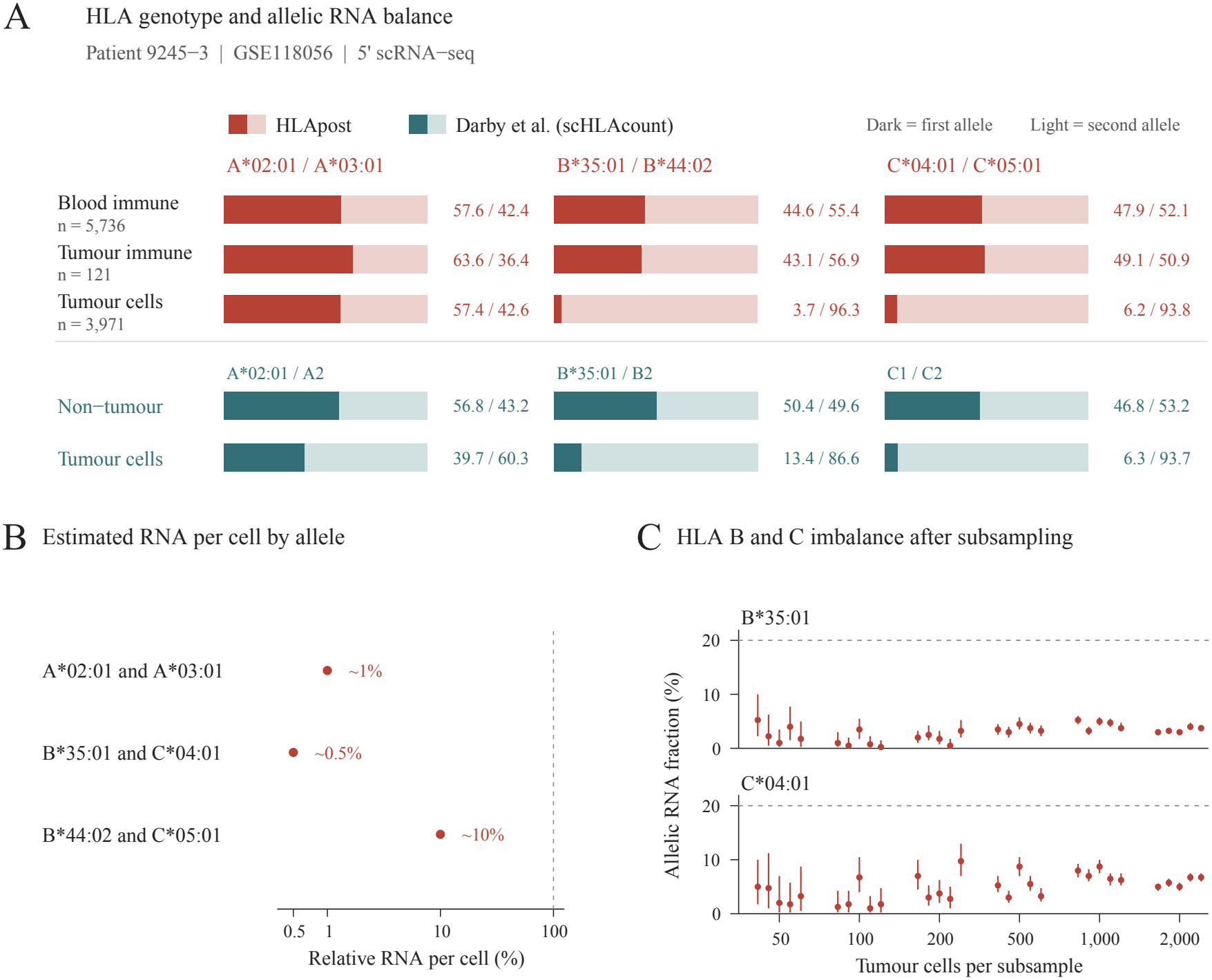
Allelic expression in patient 9245-3. (**A**) HLApost fractions (red) use the blood-derived genotype and separate blood and tumor-infiltrating immune cells. Published scHLAcount fractions (teal) use the source cell groupings and allele labels. (**B**) Allele-level UMI estimates relative to tumor-infiltrating immune cells (100%), on a log scale. (**C**) Fraction estimates and 95% credible intervals for five subsets per size, with blood genotype fixed. Dashed lines mark the study threshold of 20% of locus RNA.

To estimate relative UMI-based abundance for each allele, we multiplied the mean raw gene UMI count per cell by each allele’s inferred fraction. This places the alleles on a common abundance scale across cell groups. A nearly even split within a locus can persist while both alleles decline. Both HLA-A alleles were estimated at about 1% of their abundance in tumor-infiltrating immune cells. At HLA-B and HLA-C, the reduction was stronger for *HLA-B*35:01* and *HLA-C*04:01* than for their partner alleles (Fig. 5B). Table 7 gives estimates and credible intervals for all six alleles. Both preferentially depleted alleles met the depletion criterion in every one of the five 50-cell tumor subsets with the blood-derived genotype fixed (Fig. 5C).

**Table 7.** Allelic RNA abundance in relapse tumor cells relative to tumor-infiltrating immune cells in patient 9245-3.

| HLA allele | Relative abundance (%) | 95% CrI (%) |
|---|---|---|
| *A\*02:01* | 0.79 | 0.73–0.84 |
| *A\*03:01* | 1.02 | 0.92–1.13 |
| *B\*35:01* | 0.50 | 0.44–0.55 |
| *B\*44:02* | 9.86 | 9.62–10.10 |
| *C\*04:01* | 0.64 | 0.57–0.69 |
| *C\*05:01* | 9.34 | 9.07–9.69 |

*Note.* Each value is a percentage of the abundance of the same allele in the immune-cell reference group. Abundance is the mean gene UMI count per cell multiplied by the estimated allele fraction. Credible intervals (CrIs) propagate uncertainty in allele fractions with the observed UMI means held fixed (Supplementary Note 6).

## 5 Discussion

HLApost enables accurate HLA class I genotyping from bulk and single-cell RNA-seq, even when few reads distinguish candidate alleles. Across both 10x 3^*′*^ and 5^*′*^ benchmarks, HLApost achieved the highest accuracy at every tested cell count and maintained high accuracy in bulk RNA-seq at reduced read depths. The availability of allele-informative reads depends on both sequencing depth and transcript coverage. In our benchmarks, the proportion of HLA reads overlapping exon 2 or 3 varied widely across cohorts (Supplementary Fig. S1). HLApost makes use of reads shared by multiple alleles while reducing computation by scoring each distinct mismatch pattern only once. Incorporating population allele frequencies further improved genotyping accuracy under sparse read evidence (Supplementary Table 4B). Given a genotype, HLApost also estimates allelic RNA fractions and detects allelic depletion, enabling the investigation of HLA expression imbalance in small, biologically distinct cell populations.

Ungapped matching to coding sequences can miss evidence near indels, transcript boundaries and untranslated regions. Mapping bias can also distort allelic fractions (Aguiar et al. 2019). When few reads distinguish alleles, the candidate panel and population prior can influence typing. Strong imbalance can also favor a homozygous RNA call. A genotype inferred from a larger pool of the same donor’s cells or from matched blood can then guide quantification in rare cell populations. This approach also requires accurate sample identification. In GSE111912, for example, both 10x libraries labeled GM12891 in GEO yielded HLA class I genotypes matching NA12878 at all three loci (Supplementary Note 7). In the mixtures, increasing depth improved point estimates, but the nominal 95% interval covered only 70.6% of targets at 20,000 pairs. At that depth, coverage fell to 31.7% for mixtures with a 2% target fraction. Calibration at extreme imbalance remains a priority.

In a Merkel cell carcinoma relapse biopsy, we identified reduced abundance of both HLA-A alleles, reproduced the reported HLA-B and HLA-C imbalance, and recovered preferential depletion in five 50-cell tumor subsets. This distinction emerged when we combined allelic fractions with gene expression. The two HLA-A alleles contributed similar fractions in tumor cells, yet each had only about 1% of its estimated RNA abundance in infiltrating immune cells. Locus-wide and allele-specific reductions could affect different sets of presented peptides (McGranahan et al. 2017, Puttick et al. 2024, Sarkizova et al. 2020). Combining RNA profiling with immunopeptidomics could test whether these changes accompany shifts in peptide presentation during treatment.

## Acknowledgements

We thank Ethan Tao for his contributions to this work.

## Data availability

The 10x 3^*′*^ datasets comprise bone marrow (GSE120221) (Oetjen et al. 2018) and two lymphoblastoid cell-line cohorts (GSE205796, Schott et al. 2022 and GSE324622, Jones et al. 2026). The peripheral T-cell 10x 5^*′*^ data are available under PRJNA744851 (Minervina et al. 2022). The original bulk RNA-seq reads are available from GEUVADIS (ERP001942) (Lappalainen et al. 2013), MAGE (PRJNA851328) (Taylor et al. 2024) and CCLE (PRJNA523380) (Ghandi et al. 2019). Reads from the Merkel cell carcinoma case are available under GSE118056 (Paulson et al. 2018). The development datasets are GSE126321 (Osorio et al. 2019) and GSE111912 (Zhang et al. 2019). The numerical results underlying the benchmarks, RNA-fraction validation and case study are archived on Zenodo at 10.5281/zenodo.24122537.

## Code availability

The HLApost source code is hosted on GitHub at https://github.com/the-sim-lab/Hlapost.

